# A View from Above Reveals Hidden Dynamics into Driver–Barrier Foraging in Bottlenose Dolphins

**DOI:** 10.64898/2026.12.16.774454

**Authors:** Stefanie K. Gazda, Jolinde M.R. Vlaeyen

**Author notes:** Equal contributions. Shared first co-authors.

## Abstract

Driver–barrier foraging (DB) in bottlenose dolphins (*Tursiops truncatus*) is a rare example of role-specialized cooperative hunting in non-human mammals. During this behavior, a “driver” dolphin herds fish (*Mugil* sp.) in a circle, while one or more “barrier” individuals block the fish from escaping. Trapped fish leap from the water; dolphins capture them in the air. Although documented for over two decades from boat-based observations, coordination among individuals remains poorly understood. We compared DB bouts (N=54) recorded simultaneously from a handheld camera and from an unmanned aerial vehicle (UAV) near Cedar Key, Florida, between June and September 2024. We assessed 14 behavioral facets on both platforms: 7 previously established, 4 unresolved, and 3 novel. Established facets were consistent across both platforms, supporting earlier boat-based descriptions of DB. Unresolved and novel facets revealed new details into relative orientation of participating individuals (as well as non-participating individuals, including calves) and prey. Notably, barriers were frequently in synchrony and appeared to actively herd fish into the driver’s circle. These observations suggest that barrier dolphins may play a more active and coordinated role than previously recognized. UAV footage opens the way to testing how complementary roles are organized.

## 1. INTRODUCTION

Cooperative behaviors occur across the animal kingdom, from social insects (Queller & Strassmann, 1998), and fish (e.g., Vail et al., 2013), to birds (e.g., Massen et al., 2015; Schwing et al., 2016), carnivores (Drea & Carter, 2009; Marshall-Pescini et al., 2017; Marshall-Pescini et al., 2018), cetaceans (e.g., D’Vincent et al., 1985; King et al., 2021b; King et al., 2021a), primates (e.g., Cronin et al., 2005; Melis et al., 2006; Mendres & de Waal, 2000; Miss & Burkart, 2018; Molesti & Majolo, 2016; Suchak et al., 2014) and humans (e.g., Melis & Semmann, 2010; Tomasello et al., 2012). Cooperation requires individuals to coordinate their behavior toward a shared outcome (Pitman & Durban, 2012), and hunting is among its best-known forms (Boesch, 1994; Samuni et al., 2018; Bailey et al., 2013). A rarer and more complex form of hunting is role-specialized hunting, in which individuals perform different but complementary actions that improve the group’s chance of securing prey (i.e. division of labor; Anderson & Franks, 2001). In lionesses, for instance, some individuals act as “centers” that push prey toward “wings” positioned ahead, who then rush in to attack (Stander, 1992). Such division of labor is of particular interest because it requires individuals to coordinate different actions toward a shared outcome, linking it to the evolution of cooperation and the cognitive demands of group foraging.

Driver-barrier foraging (DB) in bottlenose dolphins (*Tursiops truncatus*) around Cedar Key, Florida, is one of the few documented examples of role-specialized foraging outside eusocial species (Gazda, 2016; Gazda et al., 2005) alongside other mammals (Stander, 1992; Hurtado et al., 2013; Boesch, 2002), with recent evidence suggesting similar dynamics in other cetaceans (Torres Ortiz et al., 2021; Domenici et al., 2025; Mastick et al., 2022). During DB, a “driver” swims rapidly in a tightening circle around a school of mullet (*Mugil* sp.) while one or more “barrier” dolphins position themselves outside the circle (Fig. 1 and Video S1). Trapped fish leap from the water and are caught in the air (Gazda, 2016; Gazda et al., 2005). What makes DB especially compelling is the cognitive and social sophistication it appears to demand. Driver and barrier roles are functionally distinct and require tight spatiotemporal coordination yet are not fixed: individuals switch between roles across bouts, and some actively choose the barrier role when several potential drivers are present (Gazda & Vlaeyen, pers. obs.), implying ongoing assessment of a partner’s ability and intent. Individuals show consistent role preferences over time, and only a subset of the population participates at all (Gazda, 2016; Gazda et al., 2005). DB bouts also seem to be coordinated using specific vocal signals (Hamilton et al., 2022), indicating that communication helps partners negotiate and maintain roles.

**Figure 1.**
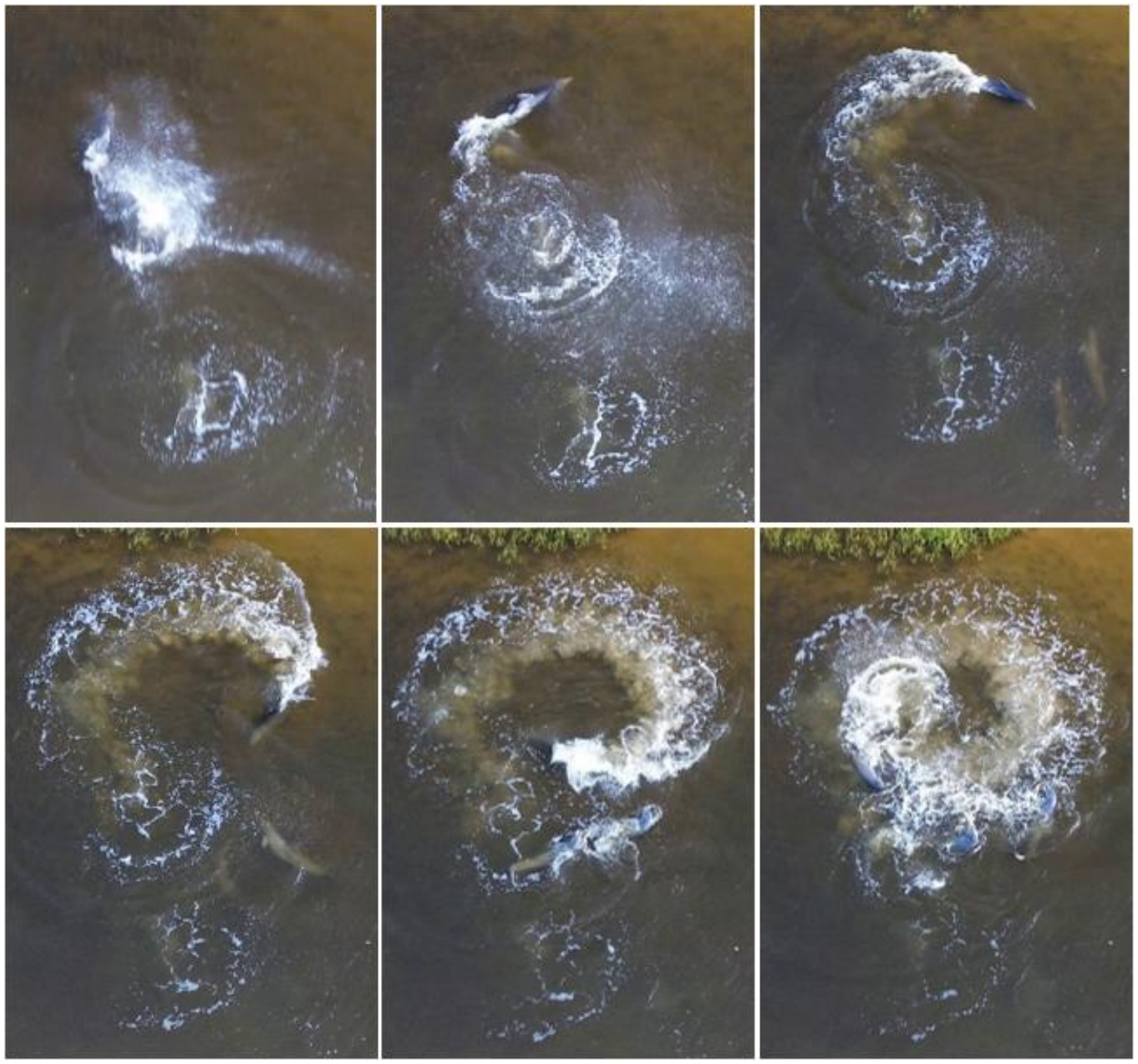
Driver-barrier foraging (DB) bout. 1. Tailslap, which not every dolphin performs before driving. 2. Dolphin starts driving in a circle. 3. Two barrier dolphins approach as driver continues circling. 4. Barrier dolphins get into position as the driver finishing; fish are visible in the middle of the circle. 5. Barrier dolphins, in synchrony, form a wall with their bodies and raise heads. 6. Driver joins in the heads up of the circle. Full video available in the supplementary materials (Video S1).

Despite over two decades of research, how participants coordinate and what exactly barriers do during DB remain poorly understood. This gap is partly a consequence of how DB has been observed. Data have typically been collected from boats, where only heads, dorsal fins and surface activity are visible. Gazda and colleagues (Gazda et al., 2005) for instance, could not record capture rates of individual barrier dolphins because animals frequently changed positions and their fins were often submerged. Positioning, fish movements and the below-surface actions of barriers have therefore been difficult to resolve. In other cetaceans, the inclusion of unmanned aerial vehicles (UAVs; Kline et al., 2025; Álvarez-González et al., 2023; Berezina et al., 2024) have revealed behaviors that boat-based observations missed. These include – but are not limited to –newly described behaviors and foraging tactics, finer-scale detail on known ones, and new examples across species (see Torres et al., 2018; Fiori et al., 2020; Szabo et al., 2024; Veys et al., 2026). Aerial video captures fine-scale behaviors, and cetaceans show little to no response to UAVs at appropriate distances (Castro et al., 2021; Fettermann et al., 2019). UAVs are therefore well suited to observing coordinated, below-surface components of DB.

### Aims

We used UAV footage to describe DB in the Cedar Key dolphins in more detail than boat-based observation allows, asking: (i) which components of DB are recorded consistently from both boat-based and UAV footage; and (ii) which additional components are observable only, or almost only, from the UAV. We then consider what these additional observations suggest about how DB is organized, and how they change the interpretation of earlier descriptions.

## 2. METHODS

### a. Study site

Data were collected between June and September 2024 along the inshore coast (within 2 km of land), between the Cedar Keys and Yankeetown (Fig. S2). The average depth is 1m, with mostly seagrass and oyster bars as substrate among small islands and inlets. The Cedar Keys and surrounding islands are federally protected islands, managed by the Lower Suwannee National Wildlife Refuge. Waccasassa Bay Preserve State Park runs from the Cedar Keys to Yankeetown and is managed by the Florida Department of Environmental Protection through the Florida Park Service. Bottlenose dolphins are frequently observed in the area, and many are permanent residents (Gazda et al., 2005; Quintana-Rizzo, 1998).

### b. Data collection

Data were collected under NOAA scientific research permit 27867. When weather permitted (e.g., calm seas, low winds and no rain), boat-based surveys were conducted following established methods (Gazda, 2016; Gazda et al., 2005; Hamilton et al., 2022), using a 14-foot Triumph boat with a 60 hp Mercury engine. Focal follows (Martin & Bateson, 1994; Altmann, 1974), lasting a minimum of 30 minutes, were conducted on driver and barrier dolphins (photo-identified from dorsal fin markings; Würsig & Würsig, 1977; Defran et al., 1990), while maintaining a distance of 10–200 m from the focal animal. During focal follows, video was recorded simultaneously using a handheld video camera (Sony Handycam HDR-SR11; hereafter “handheld”) and a DJI Mini 3.0. UAV flights were conducted only when the dolphins exhibited no avoidance behavior (e.g. increased swimming speeds, changes in group directions; Castro et al., 2021; Fettermann et al., 2019), during daylight hours and in conditions below Beaufort scale three.

Per permit regulations, the UAV was flown at heights of 30-100m above water. Video recordings were continuous and followed the focal individual if a group split occurred. Flights ended because of low battery, worsened weather, loss of visual contact, or dolphin avoidance behavior. The UAV was operated by a trained, Part 107 licensed pilot (SKG), and was retrieved from the boat using hand-catch methods by the field team.

### c. Data analysis

#### Video coding

All DB bouts recorded simultaneously from the handheld camera and UAV were selected (N=60). Only bouts where the full bout was visible on both platforms were included, resulting in 54 observations. Videos were jointly reviewed by SKG and JMRV in Windows Media Player, at playback speeds of one-half to one-quarter of normal speed. Each bout was treated as an independent observational unit, with handheld and UAV recordings matched by bout identity and timestamp. A bout was defined as beginning when the driver began swimming rapidly in a tight circle (with or without tail slaps) and ending when the participating dolphins put their heads back underwater and rolled upright (Gazda et al., 2005). Behavioral facets were scored separately for each platform using established definitions (Gazda, 2016; Gazda et al., 2005). Facets previously described in the literature were classified as *Established facets*, while behaviors known to be difficult to resolve from the boat were classified as *Unresolved facets* (e.g. individual barrier movements and orientation, and calf behaviors). Behaviors identified during informal reviews of UAV footage since 2022 but not previously described from boat-based observation were classified as *Novel facets* (barrier synchrony, fish herding, and underwater fish visibility). All facets are defined in Tables 1 and 2. Per bout, we recorded whether each facet was visible on each platform, scoring only applicable ones (e.g., calf behaviors only on bouts with a calf). To minimize potential observer bias, handheld footage was analyzed before UAV footage, without audio to prevent commentary influencing behavioral scoring (the UAV has no audio; example recordings of both platforms in Supplementary Videos S2-3).

**Table 1.** Comparison of binary detection between handheld and UAV observations (N=54). N = number of bouts in which the facet was applicable to both platforms and paired scores were available. Difference = UAV minus handheld detection percentage. Agreement = bouts with matching binary scores. UAV/Handheld only = facet detected by one platform only.

|  | **Definition based on (Gazda, 2016; Gazda et al., 2005)** | **N** | **Handheld n (%)** | **UAV n (%)** | ***Difference (pp)*** | **Agreement n (%)** | **Cohen's κ** | **UAV only** | **Handheld only** | **McNemar p** | **Holm p** |
|---|---|---|---|---|---|---|---|---|---|---|---|
| **ESTABLISHED FACETS** |  |  |  |  |  |  |  |  |  |  |  |
| **Fish caught (detected)** | Fish in the mouth of at least one dolphin. | 47 | 24 (51.1%) | 23 (48.9%) | **-2.1** | 38 (80.9%) | 0.62 | 4 | 5 | 1.000 | 1.000 |
| **Successful bouts** | At least one dolphin catching a fish; Unsuccessful: no fish caught. Complete bouts only | 48 | 24 (50.0%) | 23 (47.9%) | **-2.1** | 39 (81.2%) | 0.62 | 4 | 5 | 1.000 | 1.000 |
| **Tailslaps (detected)** | Forceful slapping of fluke on the water, creating a water splash visible by driver | 34 | 33 (97.1%) | 34 (100.0%) | +2.9 | 33 (97.1%) | - | 1 | 0 | 1.000 | 1.000 |
| **Complete bouts** | Driving circles were complete, and participants raised their heads above water; Incomplete: no complete circle; participants did not raise their heads | 54 | 48 (88.9%) | 50 (92.6%) | +3.7 | 52 (96.3%) | 0.78 | 2 | 0 | 0.500 | 1.000 |
| **Who drives** | Animals that initiated the foraging bouts (dorsal fin visible) | 54 | 49 (90.7%) | 51 (94.4%) | +3.7 | 52 (96.3%) | 0.73 | 2 | 0 | 0.500 | 1.000 |
| **Non-participating individuals** | Dolphins that do not line up as barriers but are in the immediate area and could participate | 25 | 16 (64.0%) | 21 (84.0%) | +20.0 | 14 (56.0%) | -0.09 | 8 | 3 | 0.227 | 1.000 |
| **Bout onset** | Driving tail slaps or clear up and down tail motion; rapid swimming in tight circles | 54 | 48 (88.9%) | 54 (100.0%) | +11.1 | 48 (88.9%) | - | 6 | 0 | **0.031** | **0.438** |
| **UNRESOLVED FACETS** |  |  |  |  |  |  |  |  |  |  |  |
| **Driver to barrier orientation** | Direction of heads/bodies | 53 | 13 (24.5%) | 50 (94.3%) | +69.8 | 16 (30.2%) | 0.04 | 37 | 0 | **<0.001** | **< 0.001** |
| **Barrier to driver orientation** | Direction of heads/bodies | 53 | 13 (24.5%) | 52 (98.1%) | +73.6 | 14 (26.4%) | 0.01 | 39 | 0 | **<0.001** | **< 0.001** |
| **Calf behavior** | What the calf is doing during a DB bout, and where | 19 | 4 (21.1%) | 18 (94.7%) | +73.7 | 5 (26.3%) | 0.03 | 14 | 0 | **<0.001** | **< 0.001** |
| **Barriers Trackable** | Positions of barrier dolphins can be seen throughout the whole bout | 53 | 8 (15.1%) | 51 (96.2%) | +81.1 | 10 (18.9%) | 0.01 | 43 | 0 | **<0.001** | **< 0.001** |
| **NOVEL FACETS** |  |  |  |  |  |  |  |  |  |  |  |
| **Barrier synchrony** | Two or more animals perform the same behavior at the same time (Connor et al., 2006) | 40 | 17 (42.5%) | 30 (75.0%) | +32.5 | 25 (62.5%) | 0.30 | 14 | 1 | **<0.001** | **0.014** |
| **Fish “herding”** | Barriers are seen with fish in front of them, and fish move with barrier changes in position towards the circle (this study) | 48 | 0 (0.0%) | 18 (37.5%) | +37.5 | 30 (62.5%) | - | 18 | 0 | **<0.001** | **< 0.001** |
| **Fish visible underwater** | Fish schools can be seen underwater during DB (this study) | 54 | 0 (0.0%) | 38 (70.4%) | +70.4 | 16 (29.6%) | - | 38 | 0 | **<0.001** | **< 0.001** |

**Table 2.**
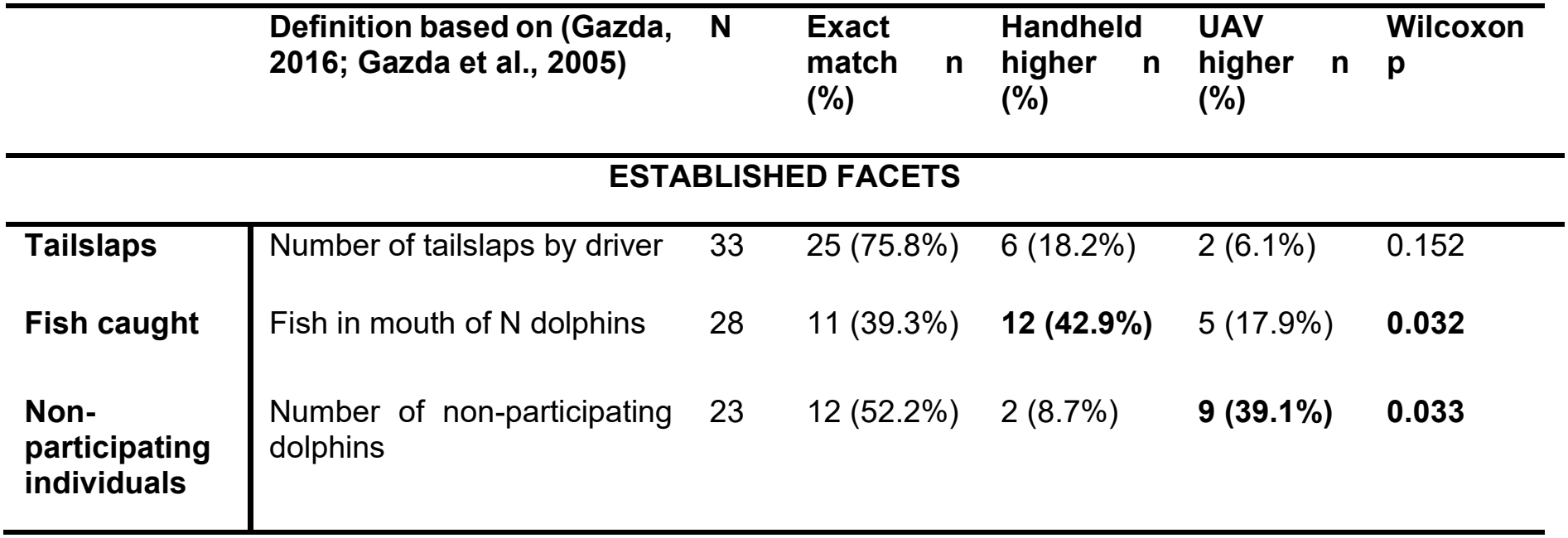
Comparison of bout counts recorded from handheld and UAV observations (N=54). Exact match n (%) = bouts with identical counts. Handheld/UAV higher n (%) = bouts in which the respective platform recorded a greater count.

|  | **Definition based on (Gazda, 2016; Gazda et al., 2005)** | **N** | **Exact match n (%)** | **Handheld higher n (%)** | **UAV higher n (%)** | **Wilcoxon p** |
|---|---|---|---|---|---|---|
| **ESTABLISHED FACETS** |  |  |  |  |  |  |
| **Tailslaps** | Number of tailslaps by driver | 33 | 25 (75.8%) | 6 (18.2%) | 2 (6.1%) | 0.152 |
| **Fish caught** | Fish in mouth of N dolphins | 28 | 11 (39.3%) | **12 (42.9%)** | 5 (17.9%) | **0.032** |
| **Non-participating individuals** | Number of non-participating dolphins | 23 | 12 (52.2%) | 2 (8.7%) | **9 (39.1%)** | **0.033** |

#### Statistical Analysis

Because neither platform represented an established “ground truth”, the analyses were designed to characterize agreement, differences in detectability, and differences in applicability between the two platforms rather than estimate accuracy or sensitivity. We calculated overall agreement as the percentage of bouts in which both platforms assigned the same score. We also quantified discordant bouts, distinguishing detections recorded only from UAV footage (UAV-only) from those recorded only from handheld footage (handheld-only). Differences in detection frequency between platforms were evaluated using exact two-sided McNemar tests (“stats” package), implemented as binomial tests. Cohen’s kappa was calculated as a measure of chance-corrected agreement (“DescTools” package (Signorell, 2023)), with 95% confidence intervals. Additionally, because multiple facets were analyzed, p-values were adjusted for multiple comparisons using the Holm test (“stats” package). Analyses were exploratory, thus interpretation focused primarily on effect sizes and descriptive patterns. For count facets, we calculated the percentage of bouts with exact agreement between platforms and summarized paired differences, defined as UAV minus handheld counts. Systematic differences were assessed using paired Wilcoxon signed-rank tests. All analyses were conducted in R (version 4.6.0; (R core Team, 2026)).

#### Inter-rater reliability

15% of the bouts (N=8) were independently assessed by a third observer blind to the study aims and consensus scores and showed good reliability (see Section S3).

## 3. RESULTS

***Question 1 – Consistently recorded components (established facets).*** Most established facets showed similar detection rates between handheld and UAV footage (Table 1; Fig. 2A–B). Detection rates differed by 3.7 percentage points or less for fish capture, bout success, tail slaps, bout completeness and driver visibility, with 80.9-97.1% agreement and chance-corrected agreement of 0.62-0.78. Two facets had slightly lower agreements. Bout onset was detected in 100% of bouts on UAV footage compared with 88.9% on handheld (six UAV-only versus zero handheld-only bouts) and non-participating individuals were detected in 84% compared to 64%, with low agreement (56%; κ = −0.09). Neither difference remained significant after Holm correction (adjusted p = 0.438 and 1.000). Exact counts agreed less well (Table 2), matching in 75.8% (Wilcoxon p = 0.152) of bouts for tailslaps, 52.2% (p = 0.033) for non-participating individuals and 39.3% (p = 0.032) for fish-capture. Handheld counts were higher for fish caught (12 vs 5) and UAV counts were higher for non-participants (9 vs 2).

**Figure 2.**
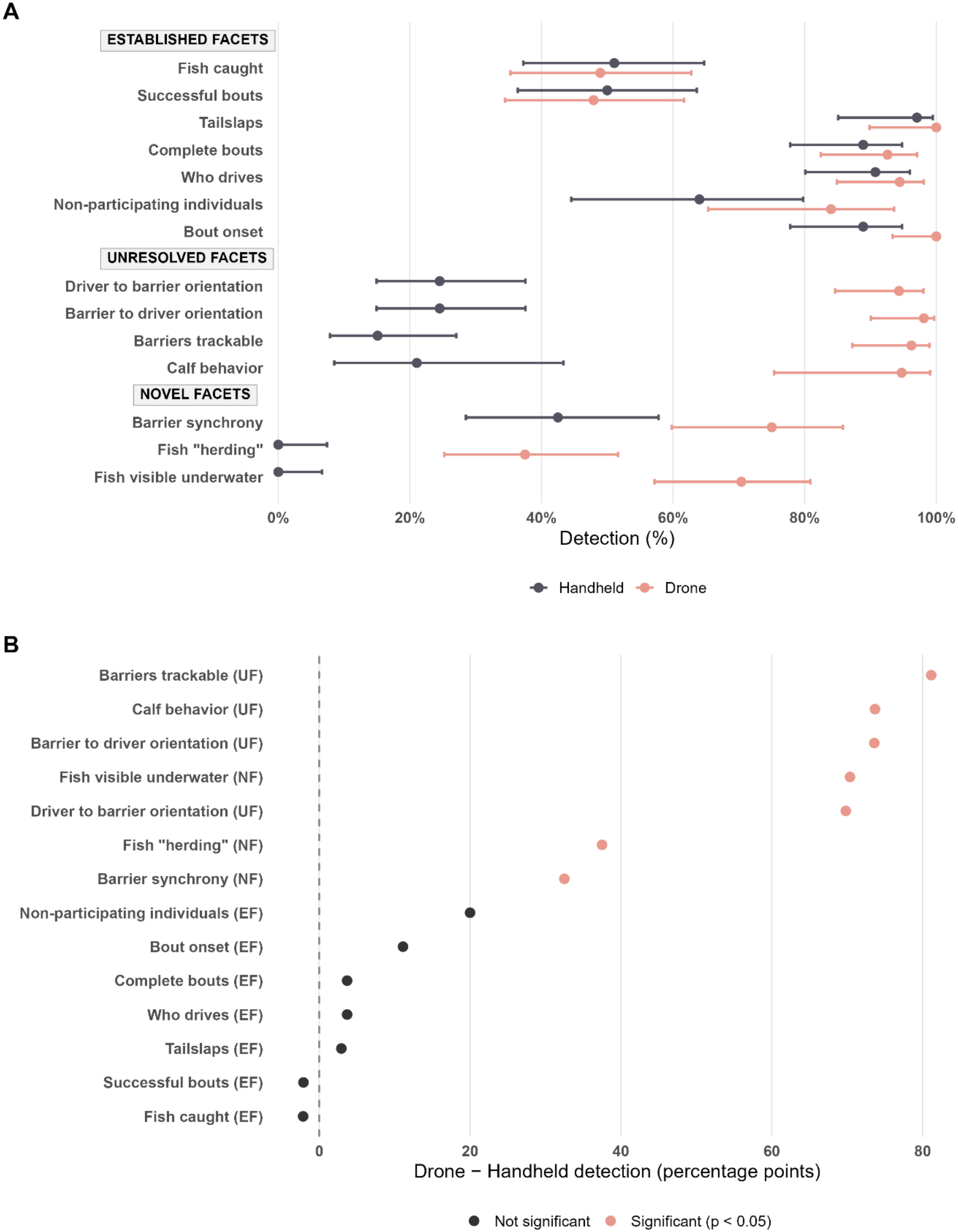
**A. Comparison of handheld and UAV detection rates with 95% confidence intervals.** Points represent the percentage of applicable bouts in which each facet was detected by handheld (blue) or UAV (salmon) observation; horizontal bars show 95% Wilson confidence intervals. **B. Difference in detection between UAV and handheld observations.** Difference in detection between UAV and handheld observations, calculated as drone detection (%) minus handheld detection (%). Positive values indicate higher detection with the UAV; negative values indicate higher detection with the handheld method. Points are colored by the result of the Holm test (salmon: p < 0.05; black: p ≥ 0.05). EF = Established Facets; NF = Novel Facets; UF = Unresolved Facets.

***Question 2 - UAV-dominant components (unresolved and novel facets).*** In contrast, every unresolved and novel facet was detected more often on the UAV (Table 1; Fig. 2A–B). For driver orientation, barrier orientation, calf behavior and barrier tracking, UAV detection (94.3-98.1%) far exceeded handheld (15.1-24.5%), with no handheld-only detections and agreement of only 18.9-30.2% (all Holm p < 0.001). Fish herding (37.5%) and underwater fish visibility (70.4%) were recorded only on UAV footage. Barrier synchrony showed a smaller but significant gap (75.0% versus 42.5%; Holm p = 0.014).

## 4. DISCUSSION

This examined what UAV footage revealed about coordination during DB beyond conventional boat-based video. UAV and handheld footage largely agreed on established facets of DB, whereas unresolved and novel behaviors, were recorded predominantly from the UAV. In the following, we explain why and consider what these additional observations suggest about how DB is organized, and how they add onto earlier descriptions.

### Consistency with established behaviors

The high agreement between platforms for most established facets of DB, including fish catches, successful and complete bouts, and tailslap occurrence, suggests that these features can be recognized consistently across different viewing perspectives. These behaviors are generally expressed at or near the water surface and are therefore relatively accessible to observation from both horizontal (handheld) and vertical (UAV) perspectives. This consistency suggests that changing the viewing perspective does not necessarily affect recognition of established behaviors. However, the UAV provided greater detail, specifically the driver’s circular movement and the extent to which the circle was completed. This distinction highlights the difference between identifying a behavioral bout and resolving the finer-scale movements through which it is performed. This is consistent with the broader use of UAVs in cetacean research, where aerial footage has provided opportunities to observe behavior, movement, and social interactions in greater detail (Álvarez-González et al., 2023; Nowacek et al., 2016). Lower agreement for bout onset and the identification of non-participating individuals further illustrates how viewing perspective can influence the interpretation of DB. From the handheld perspective, the driver’s fin could be obscured when submerged in the water, meaning that the onset of a bout was sometimes only apparent once dolphins surfaced (at the end of the bout, when they put their heads up). Similarly, the UAV made it easier to distinguish active participants from nearby individuals that did not directly contribute to the bout, suggesting that spatial relationships between individuals and the timing of behavioral transitions may be harder to resolve from a lateral perspective. This is in line with previous research resolving complex social interactions in other cetacean studies (e.g., Chung et al., 2022; Torres et al., 2018; Szabo et al., 2024). Conversely, although fish-catch detection was similar between platforms, the handheld appeared better suited to counting catches, as fish were more readily distinguished against the sky than the water (when viewed from above). Overall, these findings indicate that both platforms provide broadly consistent descriptions of established DB facets (Gazda, 2016; Gazda et al., 2005), but differed in their ability to resolve specific details.

### Non-participating individuals (including calves)

Previous studies have documented the presence of non-participants (e.g. calves (Hamilton et al., 2022) and adults (Gazda, 2016; Gazda et al., 2005)), which are individuals in the area and that could participate in DB but do not. So far, the behavior of non-participants during DB bouts has remained poorly understood. The UAV footage revealed variation in what they are doing, including one calf who left the area, waited at the edge of a bout, and occasionally interfered with the ongoing behavior (Videos S3,5-7). Although these observations are based on a single calf, they highlight the potential for aerial footage to capture interactions beyond those directly involved in prey capture. Calf proximity to DB bouts may provide opportunities for social learning, as has been proposed for other socially learned foraging strategies (Valle-Pereira et al., 2026), although proximity alone cannot establish learning. Given that DB is performed by only a subset of the population (Gazda, 2016; Gazda et al., 2005), longitudinal observations of calves their mothers and their subsequent participation in DB could help determine whether early exposure contributes to the acquisition and maintenance of this specialized foraging tactic.

### Barriers as active participants: coordination and synchrony

Previous descriptions of DB characterized barriers primarily by their role in preventing fish from escaping the driver’s circle (Gazda, 2016; Gazda et al., 2005). UAV footage revealed additional aspects of barrier behavior, including their relative orientations, movements throughout a bout, and for the first time, interactions with fish underwater. Specifically, barriers were observed moving towards the driver while “herding” fish (Fig. 3; Videos S3-4), suggesting that their contribution may extend beyond passively restricting prey escape to actively concentrating fish within the circle. This interpretation is consistent with earlier evidence that a greater number of barriers is associated with fewer incomplete bouts (Gazda, 2016). Rather than remaining in a fixed position until the driver completes the circle, barriers may adjust their movements throughout the bout in response to changes in prey position and the driver’s movements. Previous research suggested that barriers may use the driver’s echolocation as a cue for coordinating their movements (Hamilton et al., 2022), demonstrating that acoustic information may be relevant to coordination during DB. Whether the movements observed here primarily reflect responses to the driver, fish, or both remains unclear. Further investigation is therefore needed to understand how coordination among participants contributes to the execution and outcome of a bout.

**Figure 3.**
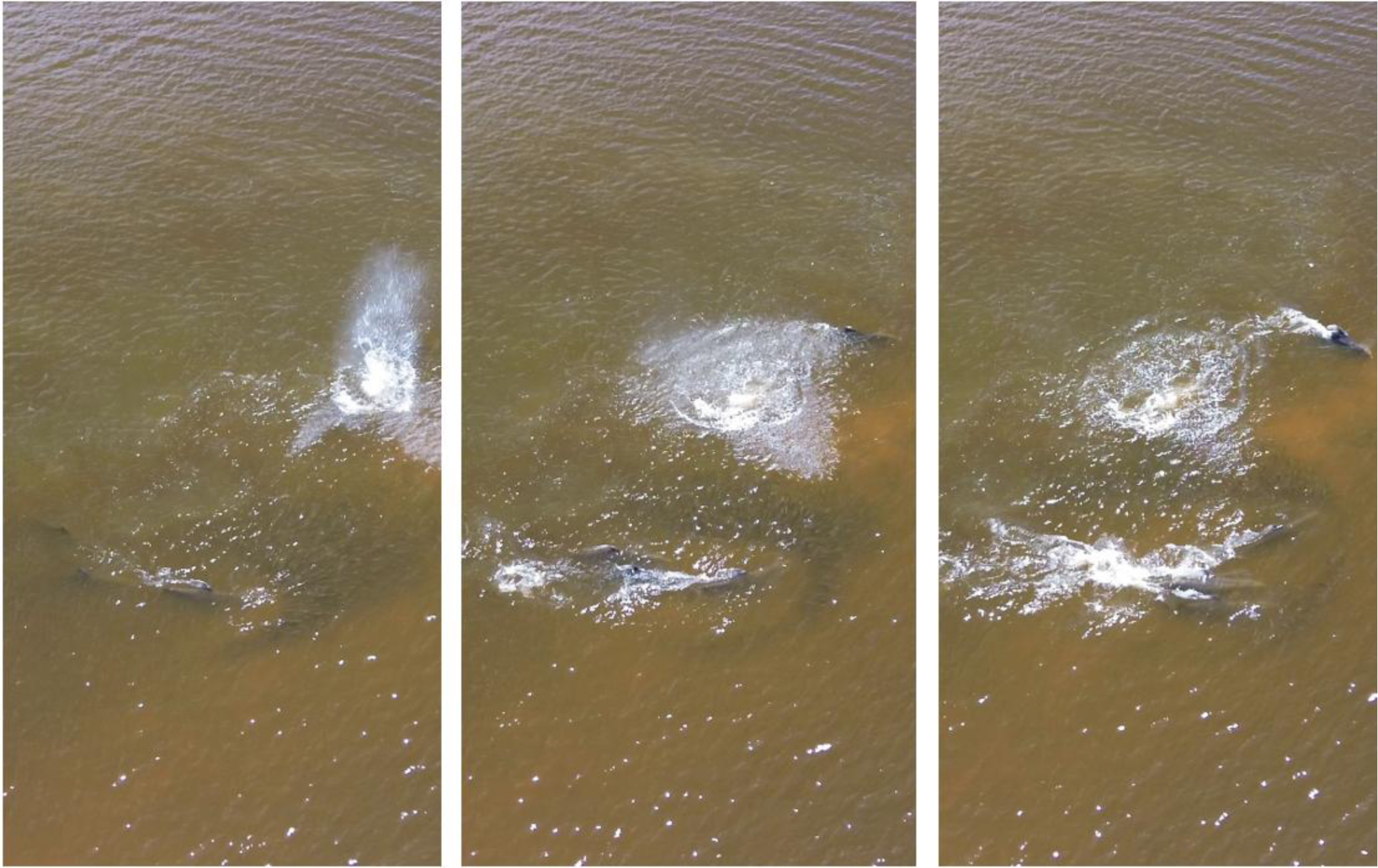
Barrier dolphins “herding” fish towards the driver. From left to right: barrier dolphins are swimming towards the circle of the driver, whilst herding a school of fish. Certain fish escape, others are stuck in the circle made by the driver. Full video is available in the supplementary materials (Video S4).

One of the most notable features revealed by the UAV footage was whole-body synchrony among barriers as the circle closed (Fig. 1; Videos S3-4). From the handheld, the visibility of the dolphins’ heads made it difficult to distinguish truly simultaneous surfacing from movements occurring in rapid succession. Synchrony occurred at the final stage of the bout, when barriers aligned their bodies to form the apparent closure of the circle, suggesting an immediate functional role in coordinating their positioning during a critical stage of prey capture. Synchrony in dolphins has been associated with affiliative behavior (Sakai et al., 2010) and alliance membership (Connor et al., 2006) and to maintaining social bonds (Hill-Cousins et al., 2025). Whether synchrony during DB serves similar social functions remains unclear, as it may also arise from responses to shared cues, such as the movement of fish or the completion of the driver’s circle. Previous research has shown that dolphins can use physical synchrony and/or vocal synchrony and signaling when coordinating cooperative tasks (Jaakkola et al., 2021); acoustic cues may be relevant to coordination during DB itself (Hamilton et al., 2022). Distinguishing between these possibilities requires observations linking barrier movements, driver behavior, prey movements and communicative signals. Further research could also examine whether synchrony varies with the number of participants, social bonds, bout completeness or prey-capture success, helping to establish whether synchrony is primarily a functional component of prey capture, a socially mediated behavior, or a combination of both.

### A spectrum of cooperative foraging strategies

Descriptions of mud-plume (Lewis & Schroeder, 2003) and mud-ring feeding (Ramos, 2021; Engleby & Powell, 2019; Pierry et al., 2024; Valle-Pereira et al., 2026) in bottlenose dolphins provide an opportunity to consider DB within the broader diversity of cooperative foraging strategies documented along Florida’s coast. Although the two behaviors share apparent similarities in how dolphins manipulate and concentrate prey, they differ in the organization of participating individuals. In DB, the driver and barriers occupy distinct roles, with the UAV footage further revealing active barrier movements and coordinated positioning during circle closure. To our understanding, the role of “barriers” in mud-ring feeding has yet to be determined (Lewis & Schroeder, 2003; Ramos, 2021; Engleby & Powell, 2019; Pierry et al., 2024; Valle-Pereira et al., 2026). Whether comparable functional components occur in mud-ring feeding, despite differences in the way dolphins create and maintain the prey-concentrating structure, remains an open question. We propose that DB and mud-ring/plume feeding may represent related configurations within a broader repertoire of cooperative prey-manipulation strategies, rather than entirely independent behavioral categories. Comparative UAV-based studies across the Gulf of Mexico, and possibly along the Latin American coast (Pierry et al., 2024) could examine similarities and differences in participant roles, spatial organization, prey responses and foraging outcomes across locations where these behaviors occur. Such research could establish whether the strategies share common behavioral components, how their expression varies with ecological conditions, and whether they are better understood as distinct tactics or as part of a continuous spectrum of cooperative foraging behavior.

## Conclusion

This study demonstrates that UAV footage complements handheld video by revealing finer-scale details of DB foraging in bottlenose dolphins. While established behavioral features were generally consistent between platforms, the UAV provided greater insight into individual movements, spatial relationships and synchrony, revealing a more active and nuanced role for barriers than previously described. Future research should investigate how barrier movements and synchrony relate to bout completeness, fish herding, and prey-capture success, and how individual roles, social context and communication contribute to DB. Comparative studies across connected coastlines could also test whether DB and mud-ring feeding represent distinct strategies or related forms of cooperative prey manipulation. Together, these approaches will advance our understanding of the organization and flexibility of dolphin foraging behavior.

## ACKNOWLEDGMENTS.

We would like to thank Carrie Cramer, Mira Johnson, Robert Sadusky and Kim Ahrens for their incredibly hard work, as well as Suzanna Mickey and Shae Keliher, without whom this work would not have been possible. We also want to thank JTH and GGG, as well as ARH. This research was funded by a DAAD and Lerner-Grey Marine Mammal research fund awarded to JMRV and private donations to the CKDP.

## AUTHOR CONTRIBUTIONS

Conceptualization: SKG, JMRV; Funding Acquisition: SKG, JMRV; Investigation: SKG, JMRV; Methodology: SKG, JMRV; Project administration: SKG; Visualization: JMRV; Writing-original draft: SKG, JMRV; Writing-review & editing: SKG, JMRV.

### Ethics Statement

All research was conducted under NOAA permit 27867 and was performed in accordance with the relevant institutional and governmental guidelines and regulations.

### Data accessibility statement

Videos are available in the supplementary materials.

### AI declaration

No artificial intelligence was used.

